# TRNseq Reveals 5′UTR Structure as a Major Determinant of Translational Control During ER Stress

**DOI:** 10.64898/2026.12.21.775890

**Authors:** Naseeb Saida, Tahani Kadah, Flonia Levy-Adam, Reut Shalgi

## Abstract

The 5′ untranslated regions (5′UTRs) of eukaryotic mRNAs contain regulatory elements essential for controlling translation. While individual mechanisms have been described, the broader contribution of 5′UTR *cis*-regulatory elements to translational control, particularly during stress, is still largely a mystery. Here, we developed TRNSeq, a novel high-throughput targeted RNA sequencing methodology that enables systematic functional screening of thousands of regulatory sequences, and used it to investigate the role of human 5′UTRs in translation regulation during ER stress. TRNSeq recapitulated and refined established principles of translational regulation, identifying upstream open reading frames (uORFs) as major regulators of translation under non-stressed conditions, with their effects fine-tuned by Kozak context and distance from the 5′ cap. Our results further provide a generalized model of ATF4-like uORF architectures in translational regulation during ER stress. Unexpectedly, during ER stress, the inhibitory effect of uORFs became substantially less pronounced. Instead, 5′UTR RNA secondary structure emerged as a dominant determinant of translational repression. Highly structured 5′UTRs mediated preferential repression, while those with more open structures were more efficiently translated. This structure-dependent regulation extended beyond ER stress to a range of proteotoxic stresses. Mechanistically, we found that this regulatory feature was dependent on PERK and eIF2α phosphorylation, but independent of eIF4A helicase or mTOR signaling. Together, our findings reveal a fundamental shift in the regulatory landscape of 5’UTRs during stress, establishing RNA secondary structure as a key determinant of ISR-mediated translational reprogramming.

## Introduction

Translation is highly regulated in all living organisms, serving as a major checkpoint in protein synthesis during stress^1^. Global reduction of translation levels occurs in response to most stress conditions^2^, and is thought to protect against additional overload of misfolded proteins in the case of proteotoxic stresses, including heat shock, ER stress and others^3^, allowing cells to rapidly shift their proteome profile to that of stress-coping and adaptive proteome^4^. mRNA-specific translation regulation is elicited through elements embedded in the untranslated regions (UTRs), mainly in the 5′UTRs of mRNAs^5^, including the Kozak sequence^6^, upstream open reading frames (uORFs)^7^, internal ribosome entry sites (IRES)^8^ and binding sites for RNA-binding proteins^9,10^. Together, these elements have been shown to modulate ribosome recruitment, scanning and initiation efficiency, under normal and stress conditions, thereby regulating differential protein synthesis under changing environments.

In particular, uORFs have been shown to play a major role in controlling translation under basal conditions^7,11^ and in different stresses^12^. A uORF-mediated translation regulatory switch is a well-known hallmark of the integrated stress response (ISR), activated by eIF2α phosphorylation, in response to different stress conditions, including ER stress^13^. The hallmark example of the mammalian ATF4 includes a specific uORF architecture ensuring translational repression of ATF4 under non stressed condition, and its substantial translation upon phosphorylation of eIF2α^14,15^. Following the fine dissection of this regulatory architecture, a handful of additional 5′UTRs^16–18^ were identified to harbor a similar architecture. More recently, genome-wide ribosome profiling studies in mammalian cells have begun to reveal broad uORF translation under non stress conditions^19–21^. Nevertheless, the prevalence and the underlying rules of stress-responsive uORF-mediated translation regulation remain largely uncharacterized on a genome-wide scale.

Regulatory features in 5′UTRs have been investigated using high-throughput massively parallel reporter assay screening technologies, providing an unbiased, systematic framework to decode the complex landscape of translational regulatory elements. 5′UTR library–based strategies have been applied in yeast^22^ and mammals^23,24^, and revealed a broad dynamic range in translational outputs encoded by 5′UTRs and the central role of upstream start sites and short motifs in translational fine-tuning under basal conditions. However, the role of 5′UTR elements during stress, a critical player in stress-mediated protein synthesis regulation, were not explored systematically.

Here we sought to systematically examine the *cis*-regulatory landscape of human 5′UTRs in translation and dissect elements controlling translation in response to ER stress in a global manner. To that end, we developed TRNSeq, a method for selective RNA-seq combined with a synthetically-designed library of over ten thousand 132 bases-long 5′ UTRs (miniUTRs), derived from the human genome. Applying this method following polysome fractionation, either in basal conditions or following ER stress, provided quantification of translation levels mediated by each miniUTR, offering a fine resolution mapping of the regulatory potential encoded by human 5′UTRs. These data allowed us to recapitulate and refine known translation features governing translation efficiency under normal growth conditions, including a broad effect of uORFs. Surprisingly, our results revealed that, in response to ER stress, uORFs play a much more subtle role in controlling translation, with the exception of the ATF4-like architectures. Instead, we uncovered that RNA structure becomes the major determinant in translational repression mediated by 5’UTRs. This mechanism was found to be dependent on PERK and eIF2α phosphorylation.

## Results

### TRNseq - a novel method for high-throughput interrogation of translation regulatory elements

To perform a high-resolution dissection of 5′UTR elements that control translation, we developed Targeted RNA-seq, termed TRNSeq. The method is based on selective RNA-seq of a specific subset of RNAs, which are part of a synthetic library of thousands of uniform length (132 base) human 5′UTR sequences (miniUTRs), cloned upstream to a fluorescent reporter, and stably integrated into cells (Fig. 1A). Specifically, we constructed a library containing 11533 miniUTRs, derived by overlapping windows from the 5′UTRs of 2621 isoforms of nearly 2000 human genes. These genes were initially chosen to represent mRNAs whose translation is stress-regulated, based on curation of several stress ribosome profiling datasets (see Methods), and included a subset of 283 genes that are not affected by stress. This library was stably introduced into U2OS cells, which were subjected to lysis and subsequent polysome profiling and fractionation, either in the absence or following 3h of ER stress (DTT, 3mM). A short stress duration was deliberately chosen in order for the dominant mode of regulation to be translational, prior to the transcriptional phase of the ER stress response taking effect^25^. ER stress strongly reduced global translation, as evidenced by the shift in the polysome profile towards monosome fractions (Fig. 1C,D). After fractionation into Monosome, Midsome (2-4 ribosomes) and Polysome (5 or more) fractions, each fraction underwent RNA extraction, followed by targeted RNA-seq (TRNseq) to sequence only the synthetic library mRNAs. Importantly, the same samples were additionally taken to RNA-seq, ribosome profiling, and total TRNSeq (without fractionation), to allow benchmarking, as well as to distinguish translation from RNA-level effects (see Methods).

**Fig. 1:**
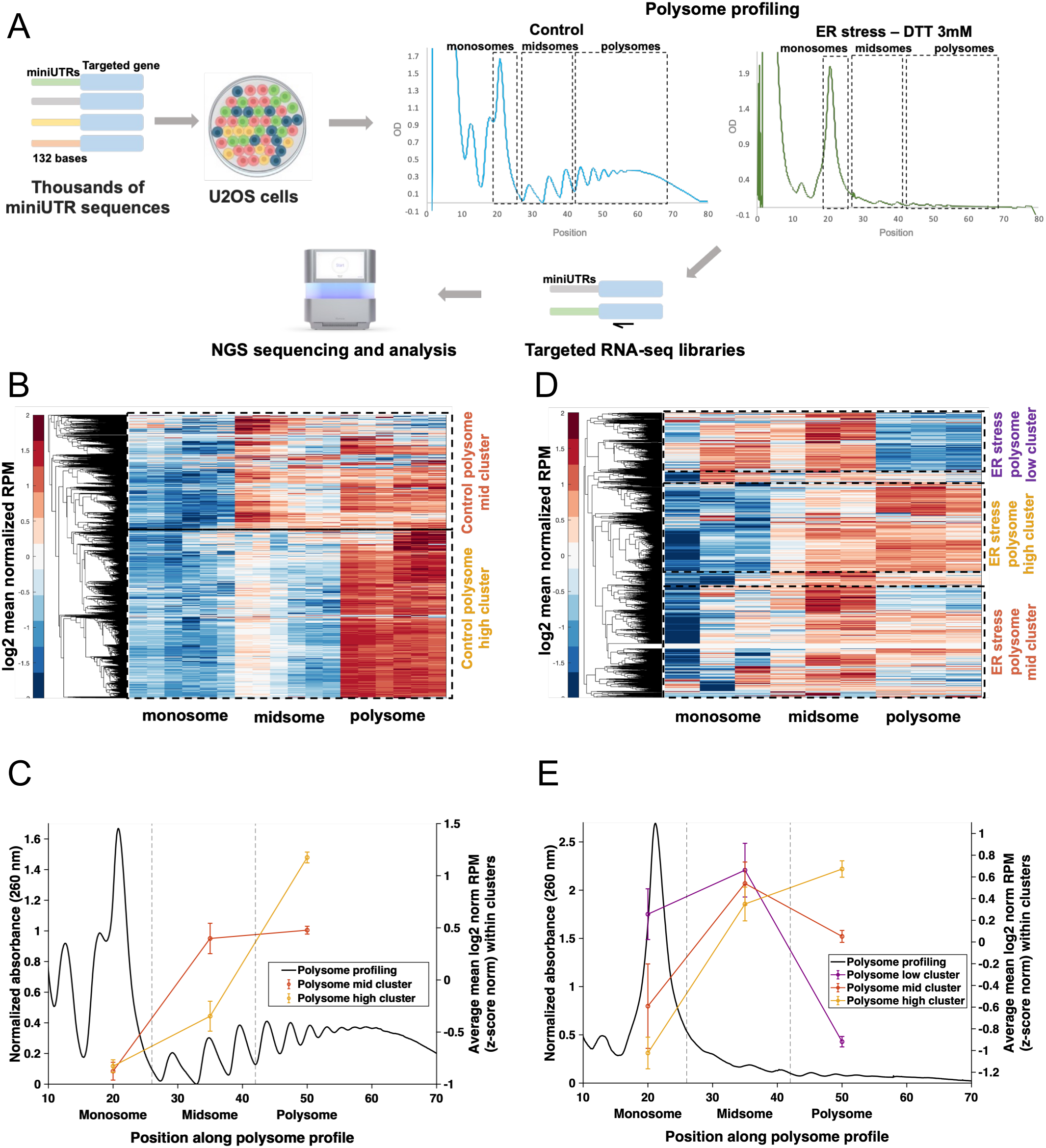
TRNseq reveals stress-specific translation regulation. (A) Schematic overview of TRNseq experimental workflow. Thousands of miniUTRs were cloned upstream to a fluorescent reporter and stably integrated into cells. Cells were subjected to either ER stress (3mM DTT) or left untreated (control). Polysome profiling was subsequently performed, followed by fractionation and construction of TRNseq libraries for next-generation sequencing and downstream analysis (see Methods). (B) Hierarchical clustering of log2 RPM values, RT-qPCR-normalized (see Methods), Z-score standardized for each miniUTR across control samples. miniUTRs were separated into two translational clusters: control polysome mid cluster (red, n=4482) and control polysome high cluster (orange, n=6389). (C) Mean log2 normalized RPM values of the two translation clusters in (B) overlaid on the control polysome profile showing the three fractions collected. (D-E) As in panels B-C, in ER stress. Three clusters emerged: ER stress polysome mid (red, n=4328), ER stress polysome-high (orange, n=3920), and ER stress polysome-low (purple, n=2265).

Each library was sequenced with at least 20 million reads, providing X1800 coverage of our synthetic miniUTR library. As total amount of mRNA are variable between polysomal fractions, we performed a fraction-wise normalization using qPCR of the reporter gene, to account for the difference in absolute levels (see Methods). We then calculated the normalized RPM (Reads Per Million) of each miniUTR in either control or stress condition, in each of the fractions, representing the quasi-absolute level of translation in each polysomal fraction (see Methods). PCA analysis of normalized RPM values showed a good overall reproducibility between 3-6 biological replicates (Fig. S1A).

### TRNseq Data Reveals Stress-Specific Translation Regulation

Clustering analysis of normalized RPM values under non stressed condition showed that miniUTRs largely fell into one of two major clusters: predominantly high polysomes representation (Control polysome high cluster), or intermediate levels at both the midsome and polysome fractions (Control polysome mid cluster, Fig. 1B,C). A similar clustering analysis done for the ER stress samples resulted in three major clusters, two of which were similar in their behavior to the unstressed cells, and one additional cluster demonstrating a substantial polysomal repression (Fig. 1D,E).

We then investigated whether the TRNSeq data recapitulated trends that were detected by a more well established method, such as ribosome footprint profiling (Ribo-seq). As Ribo-seq provides TPM at the mRNA levels, we had to transition from miniUTRs to mRNAs. To that end, we defined groups of genes, corresponding to those for which all miniUTRs elicited a similar translational behavior, i.e. belonged to the same cluster, termed “exclusive high/mid/low translation”. Interestingly, the majority of mRNAs had miniUTRs that were mixed between different translation clusters, highlighting the complexity of the *cis*-regulation encoded within human 5′UTRs, and further stressing the advantage of TRNSeq in dissecting these complexities by massively assaying short uniform-length UTR fragments. Our analysis showed that, indeed, exclusive high translation mRNAs were more highly translated and exclusive low were more lowly translated compared to background mRNAs, under both control and ER stress conditions, according to Ribo-seq (Fig. S1B,C). Importantly, none of the clusters showed any difference in mRNA levels using RNA-seq data (Fig. S1D,E), reaffirming that TRNSeq indeed specifically captures translation regulation. Interestingly, exclusive gene groups defined by unstressed condition data showed the same trend in both unstressed and ER stress Ribo-seq, while exclusive gene groups defined by ER stress data showed significant Ribo-seq differences exclusively in ER stress, but not in unstressed conditions (Fig. S1B,C). This further highlights the distinct regulation of translation by 5′UTR *cis*-regulatory elements in ER stress.

### uORFs are the major determinant of translation regulation under basal conditions

We next set out to examine different *cis*-regulatory elements and their effects on translation. We first devised a single unified Translation Score (TR score) for each miniUTR, which represents a weighted average of the RPM of the miniUTR, taking into account the number of ribosomes in each fraction (see Methods). PCA analysis showed that this metric is also highly reproducible between replicates (Fig. S2A), and the overall distributions of TR scores recapitulated the global translational repression observed in ER stress (Fig. 2A). Furthermore, TR scores were in line with translation levels from Ribo-seq, but not mRNA levels according to RNA-seq (Fig. S2B).

**Fig. 2:**
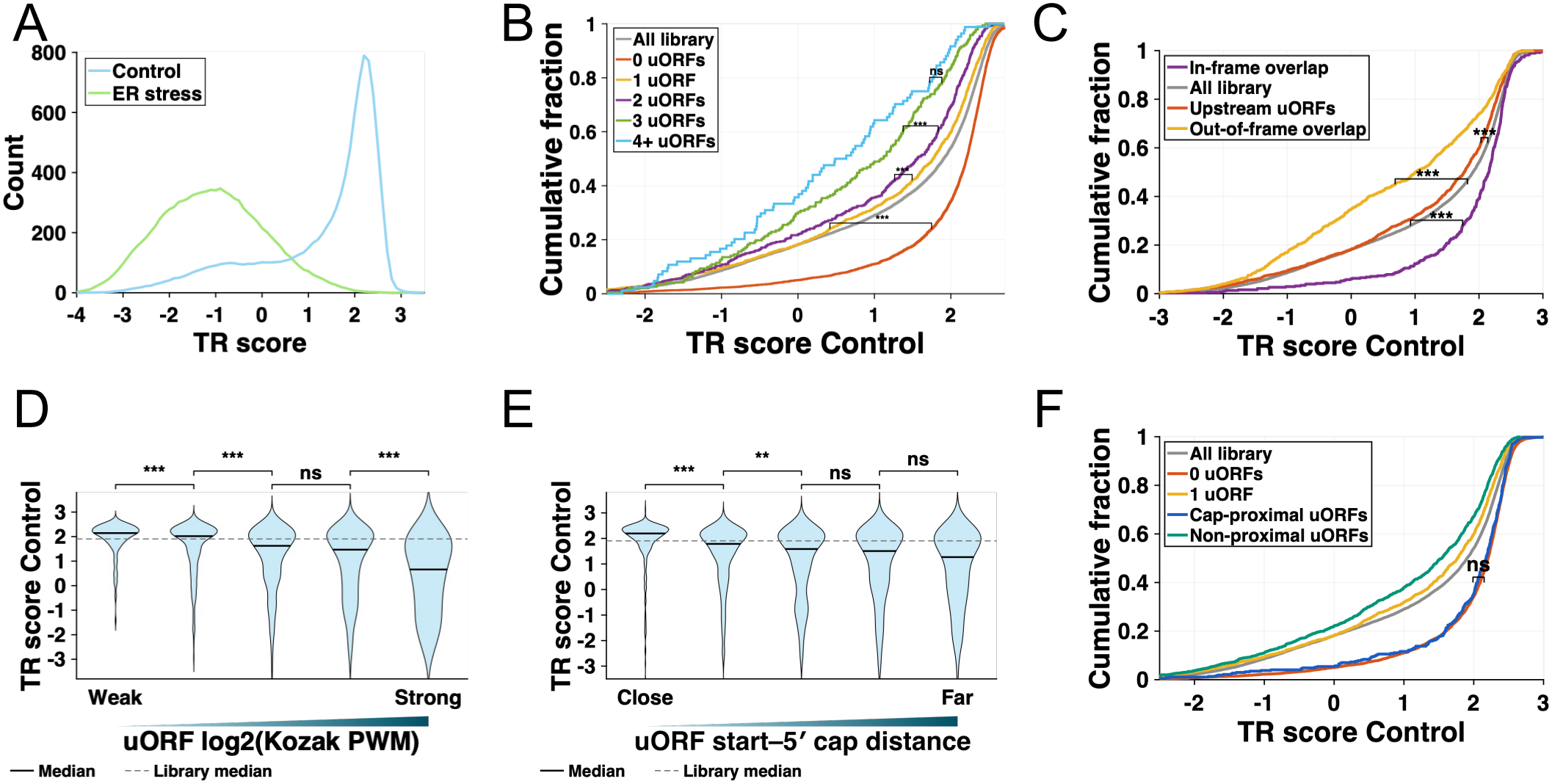
uORFs are major determinants translation efficiency in the absence of stress. (A) Distribution of TR scores for control (blue) and ER stress-treated (green) samples. (B) CDF plot of unstressed TR scores for miniUTRs stratified by the number of uORFs (0 uORFs n=4408, 1 uORF n=1616, 2 uORFs n=526, 3 uORFs n=192 and 4+ uORFs n=84), all-library distribution is shown in grey (n=10087). Statistical comparisons between each two consecutive uORF-count groups were performed using two-sided Kolmogorov–Smirnov tests. *** p<0.001. (C) CDF plot of unstressed TR scores for miniUTRs containing one uORF, classified according to uORF type: upstream (red, n=1616), overlapping out-of-frame (orange, n=1032), or overlapping in-frame (purple, n=381). KS-test p-values shown relative to the all-library distribution (n=10087). *** p<0.001. (D) Unstressed TR score distributions (y-axis) of miniUTRs stratified by uORF Kozak strength (x-axis, n=309 per bin). Analysis includes only miniUTRs containing one upstream uORF. Statistical comparisons between consecutive bins were performed using two-sided Wilcoxon rank-sum tests, with p-values adjusted for multiple comparisons using the Benjamini–Hochberg FDR procedure. *** adjusted p<0.001. Spearman’s rank correlation coefficient was calculated between the ordered Kozak strength bins and individual miniUTR TR scores gave significant anti-correlation (ρ=-0.41, p=2e-62). (E) Same as (D), miniUTRs stratified by distance between the uORF start codon and the 5′ CAP in the x-axis. ** adjusted p<0.01. Spearman’s rank correlation coefficient was calculated between the ordered distance bins and individual miniUTR TR scores (ρ=−0.29, p=1e-31). (F) CDF plot of unstressed TR scores for miniUTRs with 0 uORFs, 1 uORF, CAP-proximal uORFs (start within the first 20 bases of the 5′UTR, n=370), and CAP-distal uORFs (start after 20 bases, n=1246). This analysis includes only miniUTRs with one upstream uORF. The KS test p-value between miniUTRs with cap-proximal uORFs and those with 0 uORFs is non-significant.

Next, we turned to examine known features related to *cis*-regulation of translation. We calculated the Kozak score around the start codon of the main ORF and found that, as expected, the Kozak score was positively correlated with the TR score (Fig. S2C). Then, we examined the potential effects of uORFs on the TR score. We stratified miniUTRs according to the number of uORFs encoded within them, and found that, under non stressed conditions, translation was markedly anti-correlated to the number of uORFs within miniUTRs, such that the more uORFs there were in a miniUTR the lower its TR score distribution was (Fig. 2B). We note that the same trend was evident whether we stratified by uORFs, or simply the number of upstream start codons (uAUGs, Fig. S2D). uORFs can either be located upstream to the main ORF, or overlapping it, i.e. with a start codon upstream to the main ORF AUG, and reading frame continuing into the ORF. In addition, an overlapping uORF can potentially be in-frame with the main ORF, generating an extended protein product, or out-of-frame, with a stop codon inside the ORF. While a ribosome translating an in-frame uORF will potentially synthesize the entire, extended, protein, a ribosome translating an out-of-frame uORF will never generate a full-length protein, thereby repressing the main ORF translation, as shown before^19,26,27^. When stratifying miniUTRs according to the three uORF types, restricting our analysis to single uORF-containing miniUTRs, our data indeed showed that while a single upstream uORF was slightly inhibitory, out-of-frame overlapping uORFs were highly translationally inhibitory, consistent with previous reports^26,28^ (Fig. 2C). In-frame overlapping uORFs were highly translated, as expected (Fig. 2C). We further examined the potential effects of the Kozak context of the uORF in single uORF miniUTRs, and found an anti-correlation between the uORF Kozak optimality and the TR score (Fig. 2D), providing systematic confirmation that the more efficient a uORF is translated the less efficient the downstream main ORF will be^29^. Importantly, the length of the uORF did not show effect on the TR score (Fig. S2E), in agreement with previous reports^7,26^. Interestingly, the position of an upstream uORF within the miniUTR was highly correlated with translation: the closer the uORF was to the main ORF, the stronger was the translation inhibition (Fig. S2F), and the opposite trend was evident when looking at the distance of the uORF from the 5′CAP (Fig. 2E), while 5′CAP proximal uORFs showed a complete loss of translation inhibition (Fig. 2F). A more fine-tuned analysis revealed that when the uORF was located within 20 bases from the 5′CAP, it is completely inactive (Fig. S2G), in agreement with previous literature^30,31^.

Overall, our analyses provide systematic confirmation of many previously identified translational control features identified using other methods. Furthermore, our ability to analyze features at large scale fine-tunes known regulatory features, such as the influence of uORF positions on translational control landscape.

### uORFs effects on translation is highly diminished under ER stress

Strikingly, when performing the same analyses on ER stress TR scores, we found that the effects of uORFs on translation severely diminished (Fig. 3A, S3A). miniUTRs with no uORFs still tended to be more translated than those with a single uORF, however the difference was small and additional uORFs gave no consistent trend (Fig. 3A, S3A). The effects of uORF-main ORF positioning on translation also remained significant, albeit much less pronounced (Fig. 3B). Next, we stratified miniUTRs based of the number of overlapping uORFs, and found that out-of-frame uORFs behave similarly to upstream uORFs, whereby in non-stresses condition TR scores were anti-correlated to the number of uORFs and this effect is vanished upon stress, whereas in-frame uORF multiplicity showed the opposite effect, namely no effect in non-stress condition, and a high correlation between stress TR score and the number of uORFs (Fig. S3B,C).

**Fig. 3:**
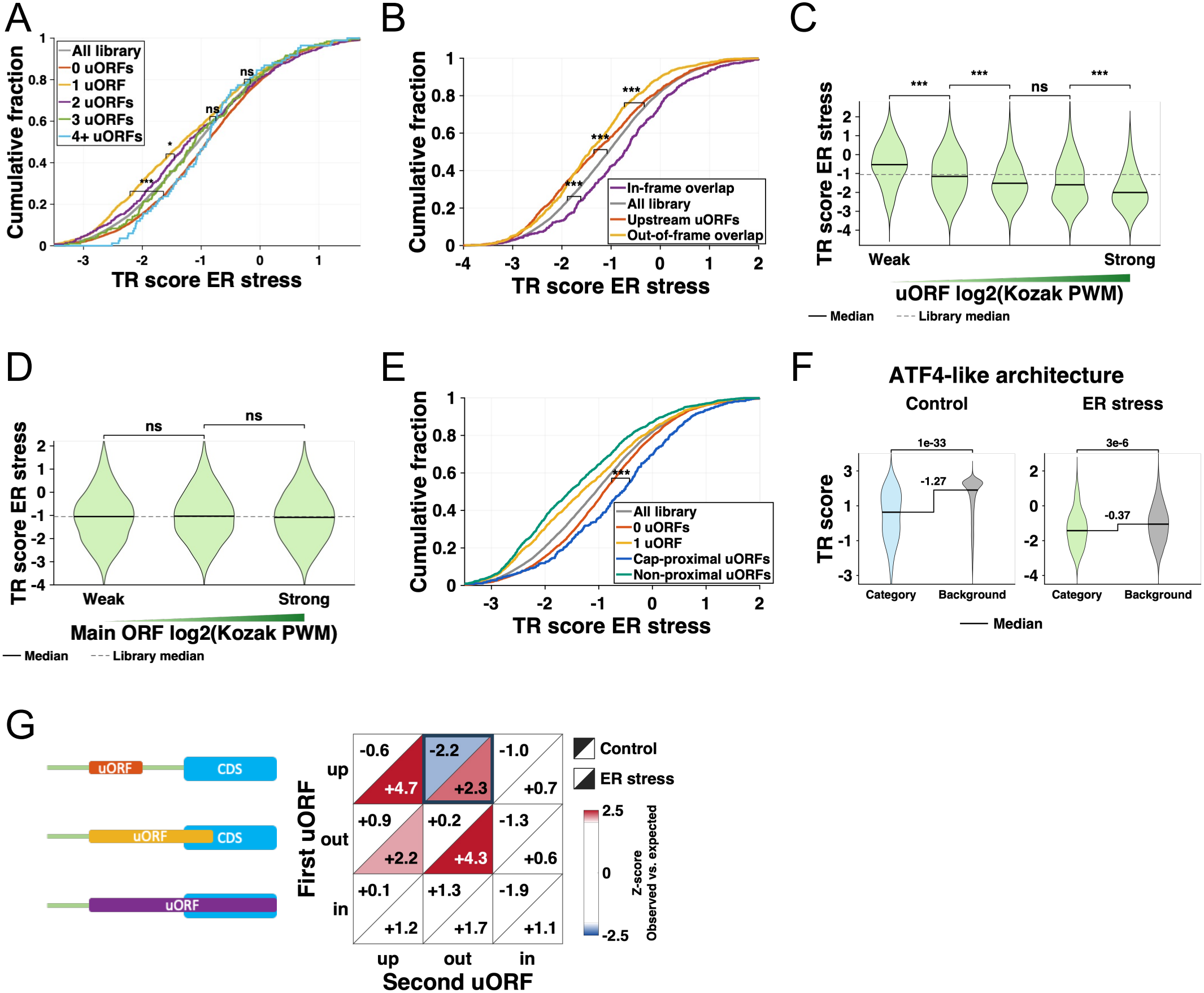
uORFs translation regulatory role is highly diminished under ER stress. (A) CDF plot of TR scores in ER stress-treated cells for miniUTRs stratified by the number of uORFs (0 uORFs n=4408, 1 uORF n=1616, 2 uORFs n=526, 3 uORFs n=192 and 4+ uORFs n=84). All-library distribution is shown in grey (n=10087). Statistical comparisons between consecutive uORF-count groups were performed using two-sided Kolmogorov–Smirnov tests. *** p<0.001, * p<0.05. (B) CDF plot of TR scores in ER stress-treated cells for miniUTRs containing one uORF. uORFs are categorized as upstream (red, n=1616), overlapping out-of-frame (orange, n=1032), or overlapping in-frame (purple, n=381). KS-test p-values presented relative to the all-library distribution (n=10087). *** p<0.001. (C) ER stress TR scores distributions (y-axis) across bins of uORF Kozak strength (x-axis, n=309 per bin). Analysis includes only miniUTRs containing one upstream uORF. Statistical comparisons between consecutive bins were performed using two-sided Wilcoxon rank-sum tests, with p-values adjusted for multiple comparisons using the Benjamini–Hochberg FDR procedure. *** adjusted p<0.001. Spearman’s rank correlation coefficient was calculated between the ordered Kozak strength bins and individual miniUTR TR scores showed a significant anti-correlation (ρ=-0.37, p=1e-51). (D) ER stress TR scores distributions (y-axis) across bins of main ORF Kozak strength (x-axis, n=3363 per bin). p-values were calculated using the Wilcoxon rank-sum test. All p-values are not significant (p>0.05). Spearman’s rank correlation coefficient was calculated between the ordered main ORF kozak strength bins and individual miniUTR TR scores showing no correlation (ρ=0, p=ns). (E) CDF plot of ER stress TR scores for miniUTRs with 0 uORFs, 1 uORF, CAP-proximal uORFs (start within the first 20 bases of the 5′UTR, n=370), and CAP-distal uORFs (start after the first 20 bases, n=1246). This analysis includes only miniUTRs with one upstream uORF. The KS-test p-value comparing miniUTRs with CAP-proximal uORFs to miniUTRs with 0 uORFs is shown, *** p<0.001. (F) TR score distributions in control (left) and ER stress-treated cells (right) for miniUTRs containing the ATF4-like uORF architecture (two uORFs: first upstream and the second overlapping the main ORF in an out-of-frame manner, n=283), compared with the background distribution of all-library miniUTRs (grey, n=10087). Rank-sum p-values and median differences are shown. (G) Heatmap showing deviations of the observed mean TR scores for nine two-uORF architectures, from those expected based on the two individual uORFs. Rows and columns represent the first and second uORF, respectively, classified as upstream (up), overlapping out-of-frame (out), or overlapping in-frame (in), as illustrated on the left. Upper-left and lower-right triangles represent control and ER stress conditions, respectively. Z-scores were calculated by the mean of the distributions after subtracting expected from observed values, and dividing by the standard deviation of the expected distribution, generated by random sampling (see Fig. S4). Positive and negative Z-scores indicate higher and lower translation than expected, respectively. The ATF4-like architecture is marked by thick borders.

Interestingly, while the uORF Kozak optimality still correlated with translational repression in ER stress (Fig. 3C), the expected correlation between the main ORF Kozak and the TR score disappeared in ER stress (Fig. 3D). Examining additional features identified in non stress conditions showed that while the effect of uORF distance from the main ORF was recapitulated in ER stress (Fig. S3D), 5′CAP proximal uORFs were found to enhance translation in the case of ER stress (Fig. 3E, S3E,F). As in non-stress condition, uORF lengths did not correlate with the TR score (Fig. S3G). Thus, while some fine-tuning features, such as uORF positioning, remained in ER stress, the repressive effects of uORF abundance on translation was largely lost.

### A generalized model for ATF4-like uORF architecture mediated regulation of translation in ER stress

We next turned to examine the classical model of a translation regulatory switch upon ER stress, which was originally found in ATF4 and a handful of additional mRNAs^14–18^. We selected miniUTRs that had two uORFs in the same positioning architecture (namely one upstream and another overlapping out-of-frame) and asked whether the ATF4-like module can be further generalized. When comparing the distribution of the TR scores of the ATF4-like group to the background distribution, we indeed found that this group recapitulated the ATF4-like translation-on switch upon ER stress, whereby TR scores were substantially lower than background under non stressed conditions, with a median difference of −1.27. Following ER stress, however, the distribution overall shifted and was much closer to that of the background, with a median difference of only −0.37 (Fig. 3F). Thus, when neutralizing other variables such as UTR length, the ATF4-like architecture itself can be generalized as a translational switch in ER stress. Examination of other two-uORF architectures showed that the two upstream uORFs configuration showed a similar trend, albeit with a substantially smaller effect size (Fig. S3H), while miniUTRs with an upstream uORF followed by downstream in-frame uORF did not show any significant change from the background (Fig. S3I). To determine whether the combined effects of two uORFs were significantly synergistic or antagonistic, we performed a random sampling analysis to generate distributions of expected TR scores across all nine possible ordered two-uORF architectures, given the observed TR scores of single uORF types (see Methods, Fig. 3G, S4). Two architectures deviated significantly from the additive expectation under control conditions, and five under ER stress (Fig. S4). Notably, the ATF4-like architecture was the only architecture that exhibited a regulatory switch behavior, with significantly stronger-than-expected repression under control conditions and higher-than-expected translation under ER stress. Two additional architectures, containing either two upstream or two overlapping out-of-frame uORFs, exhibited significantly higher-than-expected translation under ER stress, but were no different than expected in control conditions (Fig. 3G, S4). Together, these findings strengthen the non-additive general stress-dependent regulatory effects of specific uORF architectures.

Overall, our data provides support that the ATF4-like uORF architecture could be generalized as a translational switch in ER stress. Nonetheless, it is clear that the major translational effect of uORF multiplicity seen in non-stress conditions was extremely diminished in ER stress. This striking result raised the question of which other 5′UTR features might be dominant in affecting *cis*-specific translation during ER stress.

### 5′UTR structure is a key determinant of translation efficiency in ER stress

We next sought to find additional features that play a role in *cis*-regulation of translation in ER stress. We calculated the ΔTR score (Fig. S5A), namely the difference between the TR score in ER stress and the TR score under non-stressed conditions, for each miniUTR. Only a small group of ∼300 miniUTRs had a positive ΔTR score of above zero (see Methods), consistent with the overall repression of translation in ER stress. We examined several features of this miniUTR group and found that they overall tended to have more uAUGs (Fig. S5B). Another feature that showed a very distinct difference in these miniUTRs was their overall lower GC content (Fig. 4A). This trend prompted us to examine RNA secondary structure. We thus calculated the overall free energy of the RNA structure, using the Vienna RNAfold algorithm^32^, and RNA structure score was plotted as the log2 (−RNAfold minimum free energy score), such that higher scores indicate increased degree of RNA secondary structures. Here we found that while RNA structure and TR scores had no correlation in unstressed conditions, they were strikingly anti-correlated in ER stress (Fig. 4B, S5C).

**Fig. 4:**
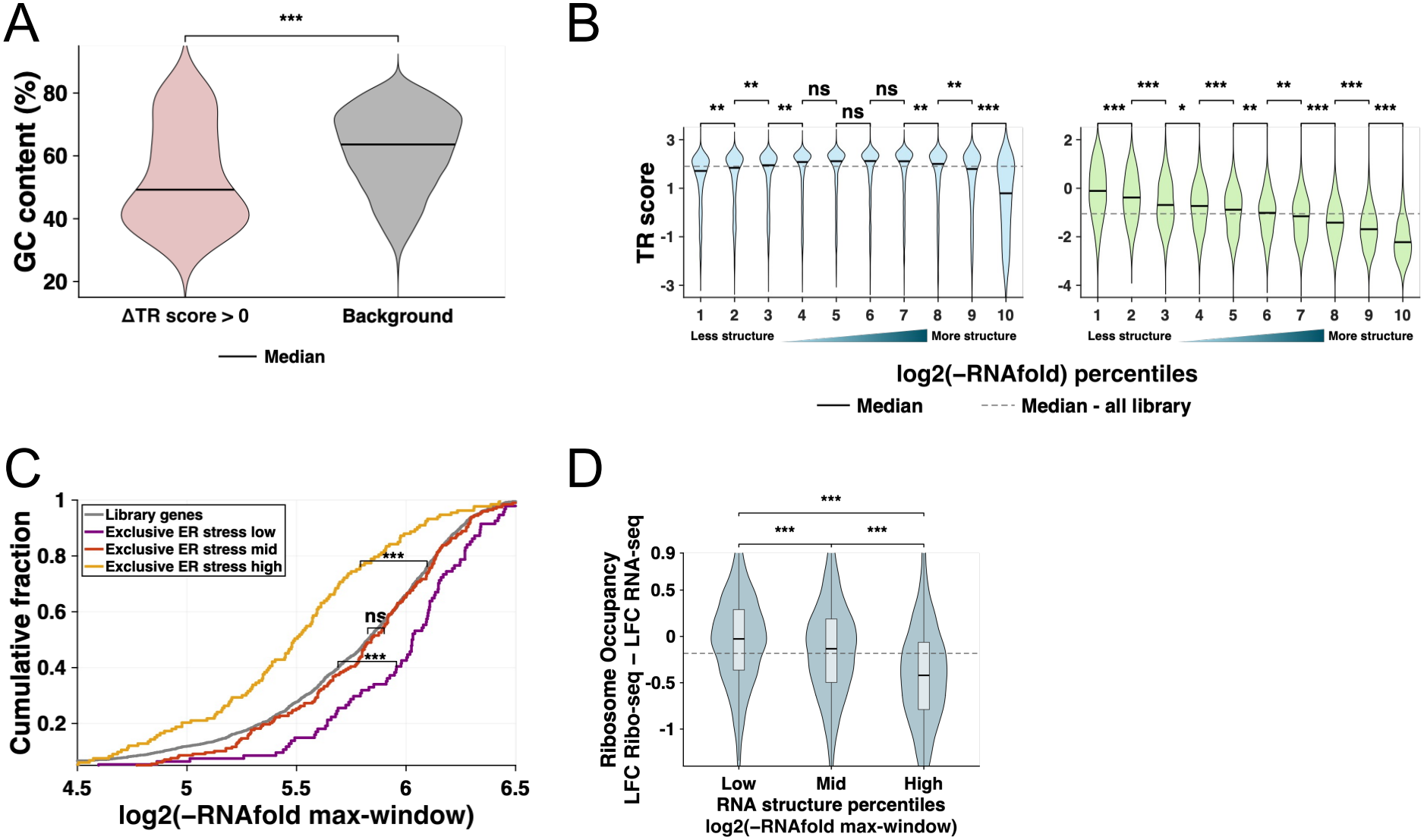
5′UTR structure is a key determinant of translation efficiency in ER stresses. (A) Distributions of GC content for the ΔTR>0 group (red, n=307) compared to the all-library background (grey, n=10087). p-value was calculated using rank-sum test. *** p<0.001. (B) Distributions of TR scores in control (left, blue) and in ER stress (right, green) across miniUTRs stratified by RNA secondary structure, defined as log2(−RNAfold) calculated using ViennaRNA (n=1009 per bin). Statistical comparisons between consecutive bins were performed using two-sided Wilcoxon rank-sum tests, with p-values adjusted for multiple comparisons using the Benjamini–Hochberg FDR procedure. *** adjusted p<0.001, ** adjusted p<0.01, * adjusted p<0.05. Spearman’s rank correlation coefficient was calculated between the ordered structure bins and individual miniUTR TR scores (control: ρ=-0.04, p=1e-5, ER stress: ρ=-0.48, p<1e-308). (C) CDF plot of 5′UTR RNA structure (maximal(log2(−RNAfold)) of 132-base window in the 5′UTR, calculated using ViennaRNA) for all library genes and for the three ER stress translational exclusive gene groups defined in Fig. S1C. KS-test p-values are relative to the all-library distribution. (D) Distributions of mRNA ribosome occupancy (log2 fold change in Ribo-seq minus log2 fold change in RNA-seq, ER stress (DTT, 3h) relative to control) stratified according to RNA-structure bins (log2(−RNAfold) of max window as in (C), n=3835 per bin). The median of the entire dataset is shown as a black dashed line. p-values were calculated using rank-sum test. Spearman’s rank correlation coefficient was calculated between the ordered structure bins and individual ribosome occupancy score and showed a significant negative correlation (ρ=-0.29, p=1e-216).

We next examined the possibility that the effect seen in ER stress might be due to preferential RNA degradation of highly structured RNAs, rather than translation regulation. To check this, we used our total TRNSeq data, which measured the overall abundance of all miniUTRs in the same conditions, and found no correlation between RNA structure and the abundance of miniUTRs (Fig. S5D), with the exception of the 10% most highly structured miniUTRs, which had significantly lower abundance than the overall population in both unstressed and stressed conditions. We note that the overall abundance of all miniUTRs were highly correlated between unstressed and ER stress conditions (Fig. S5E, person r=0.967), indicating that RNA degradation did not play a major role at the 3h timepoint.

Since GC content and RNA structure tend to be correlated, and were indeed well correlated within our population of miniUTRs (Fig. S5F), we wanted to see whether the same effect of RNA structure is evident at the level of the entire 5′UTR using Ribo-seq data. The RNA structure score for the entire 5′UTR was lowly correlated with the overall GC content (Fig. S5G). Since 5′UTR length can highly confound the structure score (Fig. S5H), we opted to examine overlapping running windows of a fixed length (132bases) over the entire 5′UTR, and assign the highest structure score of those to the entire 5′UTR, reasoning that one highly structured region may suffice to elicit translational repression. This metric was also lowly correlated with GC content (Fig. S5I). We then went back to examine the mRNA clusters defined above, namely the exclusive high, medium, and low translation (Fig. 1). Our analysis showed that the effect of structure was evident for the entire 5′UTR, whereby ER stress exclusive low-translation mRNAs had 5′UTRs which were much more highly structured, and those that were at the exclusive high-translation group in ER stress were much more unstructured compared to all 5′UTRs (Fig. 4C). Furthermore, stratifying all mRNAs by 5′UTR structure score showed that those with tight structures tended to be more downregulated in terms of ribosome occupancy in ER stress, while those with lowly structured 5′UTRs were significantly more translated (Fig. 4D).

Given the strong association between RNA structure and translation during ER stress, we next sought to establish whether structure plays a dominant regulatory role, or whether its apparent effect may be confounded by other 5′UTR regulatory features. Since both 5’UTR length and uORF content correlate with RNA structure (Fig. S5H, S5J), we performed confounder analyses while matching for 5′UTR length and uAUG count (see Methods). Importantly, the negative association between 5′UTR structure and ribosome occupancy remained significant after matching for either 5′UTR length or uAUG count (Fig. S5K-L). Furthermore, in the TRNseq dataset, where all miniUTRs have identical lengths, structure-mediated repression under ER stress was maintained regardless of uAUG counts (Fig. S5M). Together, these findings indicate that the regulatory effect of 5′UTR structure during ER stress cannot be explained by differences in 5′UTR length or uAUG count.

Overall, our results reveal a shift in the importance of 5′UTR regulatory features during ER stress, whereby the inhibitory effects of uORFs are largely diminished and RNA secondary structure emerges as a dominant determinant of translational repression.

### 5′UTR structure is associated with translation regulation in a variety of proteotoxic stresses

We next wondered if the strong linkage of 5′UTR structure with translational regulation in ER stress extends beyond DTT treatment. We therefore analyzed additional Ribo-seq stress datasets and found that the same trend was recapitulated in NIH3T3 mouse fibroblasts treated with a short treatment of Thapsigargin (Tg, 2h)^25^, as well as in NIH3T3 cells subjected to 2h of heat shock^33^ (Fig. 5A). Importantly, these trends were independent of abundance, as parallel RNA-seq data showed no correlation with 5′UTR structure (Fig. S6A). Expanding our analysis to additional stress conditions showed that the same phenomenon was widespread across various proteotoxic stress conditions, including proteasome inhibition (MG-132 in NIH3T3 cells), Oxidative (H2O2 in NIH3T3 mouse cells^34^ and sodium arsenite in HEK293 human cells^35^) and osmotic stresses (KCl in NIH3T3 mouse cells^34^), at the early times of stress (Fig. 5B). Interestingly, while a broad trend was seen for many proteotoxic stresses, 5′UTR structure did not seem to play a role in translation regulation under genotoxic stress (Fig. 5B, S6C). Interestingly, at later timepoints of stress, the trend was mostly diminished, while for some stressed it was completely absent (Fig. S6B-D). We next analyzed a dataset of heat shock-treated primary human fibroblasts, which were either young, or had undergone replicative senescence^36^. While the correlation of 5′UTR structure was evident in both young and senescent fibroblasts, the effect was much more pronounced as cells entered senescence (Fig. 5C).

**Fig. 5:**
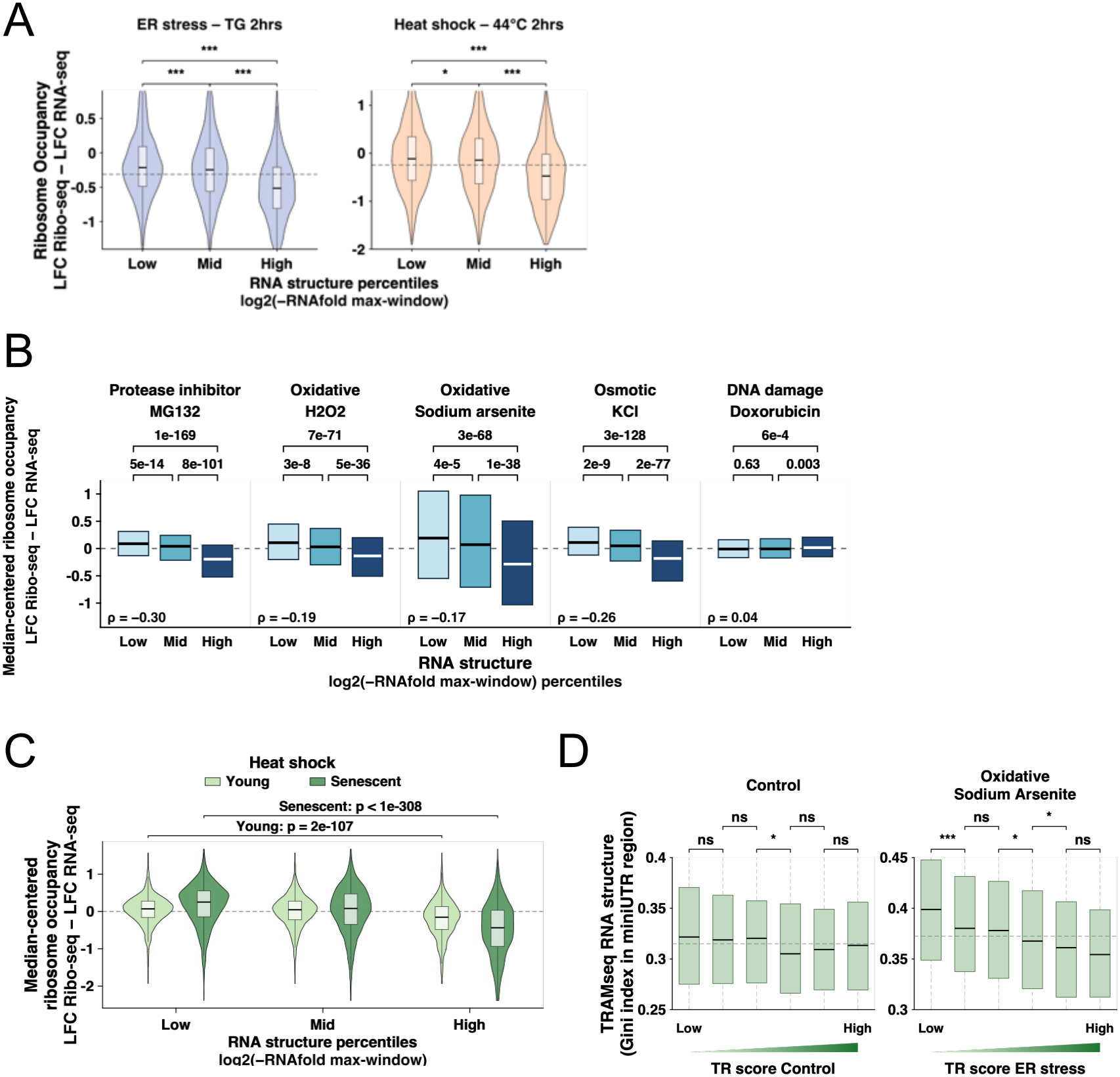
Structured 5′UTRs are associated with translational repression across proteotoxic stresses, with amplified effects in senescence. (A) Distributions of changes in ribosome occupancy (log2 fold change in Ribo-seq minus log2 fold change in RNA-seq) under ER stress (TG - thapsigargin, 2h, left, bright purple, n=2611 per bin) and heat shock (44^0^C, 2h, pink, n=2562 per bin) relative to control conditions. Transcripts were stratified into bins based on predicted 5′UTR structure (log2(−RNAfold) score of the most structured window, calculated using ViennaRNA). The median of the entire dataset is indicated by a black dashed line. p-values were calculated using the Wilcoxon rank-sum test. Spearman’s rank correlation coefficient was calculated between the ordered structure bins and individual ribosome occupancy score (ER stress: ρ=-0.27, p=5e-136, heat shock: ρ=-0.23, p=4e-94). *** p<0.001, * p<0.05. (B) As in (A) but for additional stresses, including proteasome inhibition (MG132, 2h, n=2872 per bin, ρ=−0.30, p=1e-182), oxidative stress (H₂O₂, 2h, n=2863 per bin, ρ=−0.19, p=7e-73), oxidative stress (sodium arsenite, 45min, n=3521 per bin, ρ=−0.17, p=2e-68), osmotic stress (KCl, 2h, n=2863 per bin, ρ=−0.26, p=1e-134), and DNA damage (doxorubicin, 2h, n=2872 per bin, ρ=0.04, p=6e-4). For each treatment, changes in ribosome occupancy were centered by subtracting the median of the entire dataset (dashed line). Boxes represent the interquartile range, with horizontal lines indicating group medians. (C) As in (A) showing senescent WI-38 primary fibroblasts, young (light green, n=3586 per bin, ρ=−0.21, p=9e-108) and senescent (dark green, n=3586 per bin, ρ=−0.38, p<1e-308) subjected to heat shock for 2h. The difference in median ribosome occupancy changes between the high and low RNA structure bins (Δ median, High − Low) was −0.224 and −0.689 for young and senescent cells, respectively. (D) Distributions of experimentally measured RNA secondary structure (TRAM-seq Gini index within the miniUTR region) under control conditions (left) and stress (right), stratified into six bins of increasing control and ER stress TR scores, respectively (n=611 per bin). Statistical comparisons between consecutive bins were performed using two-sided Wilcoxon rank-sum tests, with p-values adjusted for multiple comparisons using the Benjamini–Hochberg FDR procedure separately for each condition. ***adjusted p<0.001, **adjusted p<0.01, *adjusted p<0.05.

Finally, we wanted to verify that our observed trends held true using experimentally-measured 5′UTR structures. To that end we used the recent dataset by Farenhem K et al.^37^, and correlated TR scores with TRAMseq RNA structural measurements in either unstressed U2OS cells, or following Oxidative stress (Arsenite). Our analysis showed that stress experimentally-measured RNA structure showed significant anti-correlation with our stress TR scores, but no correlation was observed for unstressed cells data (Fig. 5D). Therefore, RNA structure of 5′UTRs is a major player linked to translation regulation in human and mouse cells, under a wide variety of proteotoxic stress conditions, with exacerbated effects in senescence.

### The regulatory effects of 5′UTR structure are mediated by PERK and eIF2α phosphorylation

Finally, as the major events controlling ER stress translation are PERK activation and its downstream eIF2α phosphorylation, we asked whether the role of 5′UTR structure in translational control was downstream of the PERK pathway. We first analyzed Ribo-seq data of ER stressed MEFs that were either WT (PERK +/+) or knocked-out for PERK (PERK-/-)^38^. While PERK +/+ MEFs data showed the same association between 5′UTR structure and translational repression in ER stress, this effect was completely gone in the PERK -/- MEFs (Fig. 6A). This result suggested that the effect of RNA structure on *cis*-regulation in ER stress was downstream of PERK.

**Fig. 6:**
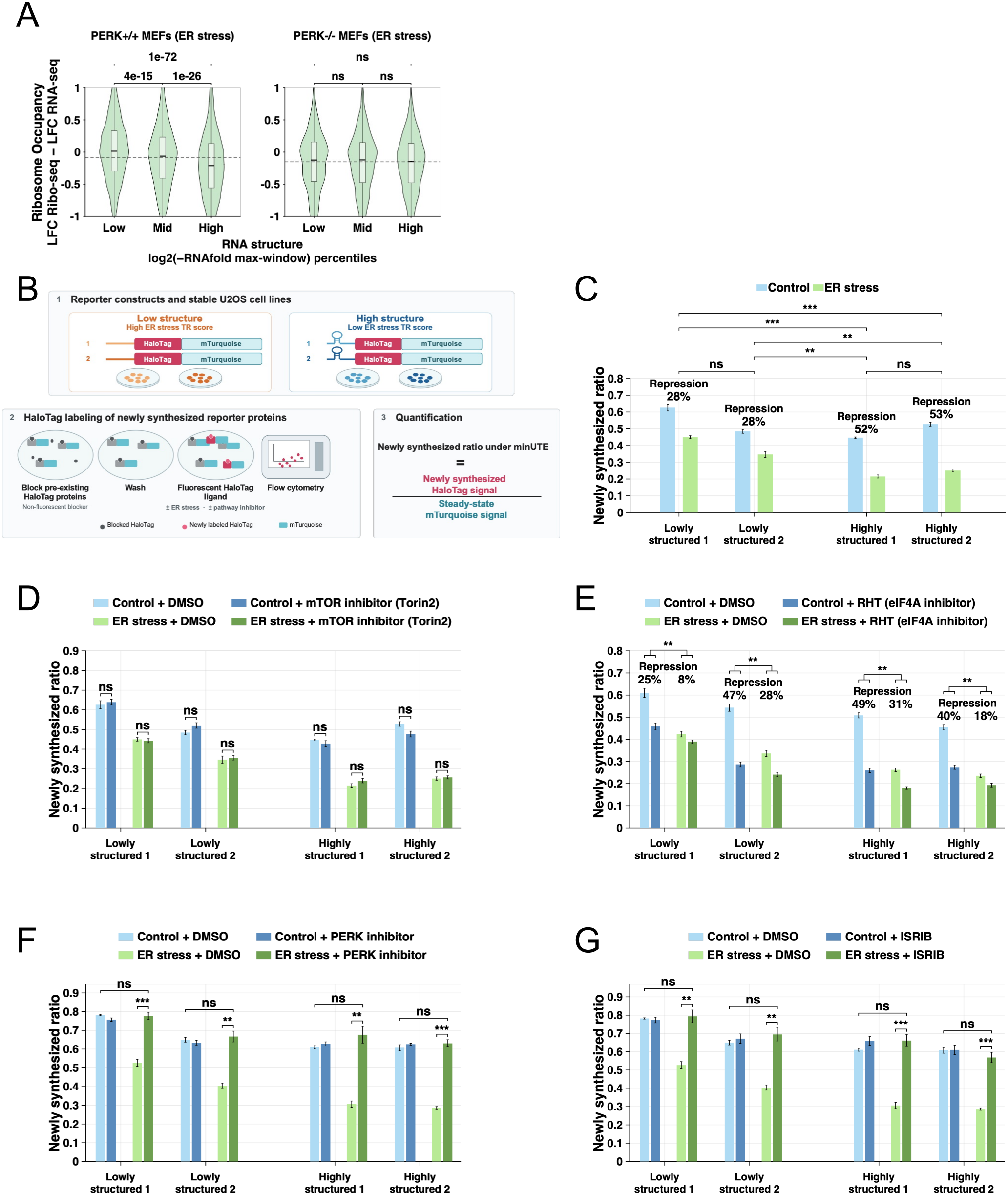
The regulatory effects of 5′UTR structures are PERK and eIF2α phosphorylation dependent. (A) Distributions of mRNA ribosome occupancy (log2 fold change in Ribo-seq minus log2 fold change in RNA-seq) under ER stress induced by thapsigargin (2h), relative to control conditions in wild-type (PERK+/+, left) and PERK-knockout (PERK−/−, right) MEFs. Transcripts were stratified into three bins of increasing predicted 5′UTR secondary structure (log2(−RNAfold) score of the most structured window, calculated using ViennaRNA, n=2758 per bin). The median of the entire population is shown by a dashed black line. p-values were calculated using two-sided Wilcoxon rank-sum tests. Spearman’s rank correlation coefficient was calculated between the ordered RNA structure bins and individual changes in ribosome occupancy showing significant negative correlation that disappeared in PERK -/- cells (PERK+/+, ρ=−0.20, p=2e-75, PERK−/−, ρ=0, p=ns). (B) Schematic overview of the experimental workflow for quantifying newly synthesized reporter proteins. Selected miniUTRs, including two highly structured and two with low secondary structures, were cloned upstream of a reporter cassette containing HaloTag fused to mTurquoise fluorescent protein. The constructs were stably expressed in U2OS cells. Pre-existing HaloTag proteins were blocked using a non-fluorescent HaloTag ligand. After washing, cells were treated with a fluorescent HaloTag ligand in the presence or absence of stress, with or without pathway inhibitors, labeling only concomitantly newly synthesized proteins. HaloTag and mTurquoise fluorescence were then measured by flow cytometry. Newly synthesized protein expression driven by each miniUTR was quantified as the ratio between the median of HaloTag signal and the median of mTurquoise signal. (C) Representative experiment measuring newly synthesized reporter protein from 4 miniUTR constructs: two highly structured miniUTRs and two lowly structured miniUTRs. Blue bars: control conditions, green bars: ER stress. Presented are mean and SEM of n=3 biological replicates. The repression magnitude between control and ER stress is shown for each clone. Statistical comparisons were performed using t-test. *p<0.05, **p < 0.01, ***p < 0.001. (D) As in (C) upon mTOR inhibition (Torin2, dark bars) or DMSO (bright bars). (E) As in (C) upon eIF4A inhibition (RHT, dark bars) or DMSO (bright bars). Statistical comparisons using t-test between the repression magnitude under control conditions and under ER stress are shown. (F) As in (C) upon PERK inhibition (dark bars) or DMSO (bright bars). Statistical comparisons using t-test between ER-stressed cells with and without PERK inhibition, as well as between ER-stressed cells treated with PERK inhibitor and untreated control cells, are shown. (G) As in (C) upon ISRIB treatment (dark bars) or DMSO (bright bars). Statistical comparisons using t-test between ER-stressed cells with and without ISRIB, as well as between ER-stressed cells treated with ISRIB and untreated control cells, are shown.

To further investigate this hypothesis, we selected two highly structured miniUTRs with low ER stress TR scores and two lowly structured miniUTRs with high ER stress TR scores based on TRNSeq data. We then generated stable U2OS cell clones expressing each reporter and quantified de novo protein synthesis mediated by miniUTRs following 3 hours of ER stress (Thapsigargin) using short pulse labeling with a fluorescent HaloTag ligand (after blocking) and flow cytometry, while mTurquoise fluorescence served as an internal normalization control (see Methods, Fig 6B).

Highly structured miniUTRs exhibited significantly stronger translational repression under ER stress (48–57%) than lowely structured miniUTRs (22–40%), consistently across all independent biological replicates (Fig 6C, S7A). Differences between clones within each structural group were largely non significant (Fig 6C, S7A). These results further validate the contribution of 5′UTR secondary structure to translational repression under ER stress.

We next investigated the contribution of several major translational regulatory pathways to this phenomenon. Inhibition of mTOR using Torin2 had no substantial effect on the structure-dependent repression pattern (Fig 6D, S7B), suggesting that mTOR signaling is not involved in this regulation. Interestingly, inhibition of the RNA helicase eIF4A using RHT^39^, resulted in significant translational repression, that was much stronger in unstressed conditions compared to ER stress (Fig 6E, S7C), suggesting that eIF4A was not a major player in structure-mediated effects in ER stress. Finally, inhibition of PERK abolished the structure-dependent differences in translational repression and restored reporter synthesis levels to near control conditions (Fig 6F, S7D). Similar results were obtained following ISRIB treatment (Fig 6G, S7E), a drug which counteracts the downstream effects of eIF2α phosphorylation. Together, these findings suggest that 5′UTR structure-mediated translational repression during ER stress are downstream of the PERK–eIF2α axis.

Collectively, our results revealed a novel effect for 5′UTR structure as a major transcriptome-wide regulator of *cis*-translation in ER stress, potentially playing a role in a wide variety of stress conditions, as a previously unappreciated player in ISR-mediated translational control.

## Discussion

The TRNSeq approach developed in this study combines polysome profiling with a massively parallel reporter assay to systematically quantify the translational regulatory effects of thousands of human 5′UTR-derived sequences across cellular conditions. While ribosome profiling enables transcriptome-wide measurements of ribosome occupancy^19,40^, dissecting individual regulatory features remains challenging due to the complexity of endogenous UTRs. By maintaining a uniform 5′UTR length and identical coding sequences and 3′UTR, TRNSeq extends previous large-scale approaches^22,23^, enabling the first systematic large-scale dissection of translational *cis*-regulatory elements during ER stress.

Under basal conditions, TRNSeq recapitulated established principles of uORF-mediated translational regulation, while providing a finer quantitative characterization of the effects of uORF number, Kozak strength, position and reading frame^7,26,41^. Previous studies demonstrated that proximity of the initiation codon to the 5′ cap promotes leaky scanning^30,31^. Consistent with these findings, our large-scale analysis revealed that uORFs initiating within approximately 20 nucleotides of the 5′ cap exert minimal translational inhibition. This may reflect the spatial requirements of the 40S ribosomal subunit, which contacts approximately 17 nucleotides upstream of the start codon, potentially limiting recognition of highly cap-proximal AUGs^42^.

Activation of the ISR leads to eIF2α phosphorylation, limiting global translation initiation while enabling selective translation of stress-responsive transcripts^13,43,44^. While our findings generalize the regulatory switch underlying ATF4 translation to diverse 5′UTR sequence contexts^14–17,45^, the overall inhibitory effect of uORF multiplicity largely disappeared during ER stress. This may reflect altered initiation and reinitiation at uORFs due to reduced ternary complex availability. In addition, as coding sequences generally tend to be more structurally open compared to 5’UTRs^46,47^, the more open predicted structure of uORF-rich 5′UTRs may partially compensate for their inhibitory effects during ER stress (Fig. S5J, S8). Interestingly, while the inhibitory effect of overlapping out-of-frame uORFs diminished during ER stress, multiple overlapping in-frame uORFs became beneficial. These observations may reflect the changing probability of initiation at individual AUGs: whereas high ternary complex availability under basal conditions may increase the likelihood of initiation at out-of-frame uORFs, under conditions of limited initiation efficiency, multiple in-frame uAUGs may increase the overall probability of productive initiation.

A central finding of our study is the increased sensitivity of translation to 5′UTR secondary structure during ER stress, which extended to diverse proteotoxic stresses. Previously, introducing moderately stable stem-loops into the Drosophila Hsp70 5′UTR was shown to abolish translation during heat shock while having little effect under basal conditions^48^. Additionally, ribosome profiling in heat-shocked yeast reported that translationally repressed mRNAs had longer and more structured 5′UTRs than translationally induced mRNAs^49^, although the contributions of length and structure were not disentangled. TRNSeq allowed us to establish that increased structural sensitivity during ER stress occurs independently of length. Interestingly, a previous biochemical study demonstrated that even modest increases in β-globin 5′UTR secondary structure increased the concentration of eIF2 required for efficient 48S initiation complex assembly, while supplementation with purified eIF2 abolished structure-dependent differences in translation efficiency^50^. Consistent with this observation, both PERK inhibition and ISRIB treatment abolished the differential translational repression of highly and weakly structured 5′UTRs during ER stress. We therefore propose that reduced ternary complex availability upon ISR activation disproportionately impairs translation initiation on mRNAs with highly structured 5′UTRs, without requiring reduced eIF4A activity. This model is further supported by the exacerbation of structure-dependent translational repression in senescent cells, which exhibit altered ISR signaling and enhanced stress-dependent translational responses^36,51^, and its weakening during prolonged stress, potentially reflecting ISR adaptation through GADD34-mediated eIF2α dephosphorylation^52^.

In summary, our findings reveal a condition-dependent remodeling of the hierarchy of 5′UTR *cis*-regulatory elements. Whereas uORFs are major determinants of translation under basal conditions, 5′UTR secondary structure emerges as a dominant determinant of translational repression during ER stress, potentially representing a widespread, previously underappreciated regulatory feature of the ISR.

## Methods

### 5’UTRs library design

In order to select candidate mRNAs for the screen, we calculated the stress Translation Efficiency (TE) change using 8 stress datasets with matched Ribo-seq and RNA-seq data, by subtracting the change in RNA-seq log2(TPM) between treatment and control from the corresponding change in Ribo-seq log2(TPM). Five of the datasets were generated in our laboratory using NIH-3T3 mouse cells treated with H2O2, KCl, MG132, Doxorubicin or heat shock at two time points, early (2hrs) and late (7hrs). The remaining 3 datasets were obtained from GEO and included human HEK293T cells treated with sodium arsenite^35^, Thapsigargin^53^ and Tunicamycin^54^. A total of 2946 and 698 genes had a significant TE change in at least in one condition in mouse or human data respectively. This gene set was combined with a set of 283 housekeeping genes that did not show a change in their level of transcript and translation in the majority of the conditions. After combining, bogus genes (genes that do not have a canonical name yet) were removed from the library, to get a total of 3550 genes. Next, for genes with significant TE changes, all expressed isoforms (TPM>1 using RSEM package^55^) and for the housekeeping genes, the highest expressed isoform, were selected to generate the library. 5’UTR sequences were downloaded from the UCSC genome browser database (RefSeq hg19)^56^. To generate the library, 5’UTRs shorter than 132 bases were removed and 5’UTRs longer than 1500bp, were shortened to 1500bp from the main ORF start codon. Next, to generate the sequences of miniUTRs, 5’UTRs were cut to 132bp overlapping regions with 66 bases overlap starting from the 3’end of the sequence (the base upstream to the AUG) to obtain all the regions in the original frame with the main ORF start codon. Next, for miniUTRs with more than 90% similarity, one representative miniUTR was retained, and the others were removed from the library. Adapter and cloning sequences were added to the miniUTRs: fwd - TCACAACTACACCAGAAGctatataagcagagct and rev - atggcagaaatcggtaGCAACACTTTGACGAAGA. The library was ordered from TWIST Bioscience (California, USA).

### Library cloning

In the first cloning step, the oligonucleotide pool was amplified by PCR, with primers complementary to the adaptor sequences (see Table S1). The PCR was set up as a 250µl mix with 10 ng template and Phusion polymerase (NEB, M0535), then divided into 5 tubes with 50ul each. Amplification included 14 cycles at a Tm of 57°C. The PCR product was purified using AmpureXP beads (Beckman, A63881) at a 2:1 beads:sample ratio according to the manufacturer’s protocol. TapeStation (Agilent Technologies, #5067-5584) was performed to the PCR product to ensure library quality. Next, we performed a second PCR, to elongate the overlapping region with the reporter plasmid, and to remove the first step adapter sequence from the insert (see Table S1). To this end, 40ng of the first PCR product was added to 2.4ml PCR reaction mix, then divided into 48 50ul reactions. Amplification continued for 15 cycles at a Tm of 48°C. Then the pooled PCR product was concentrated using isopropanol precipitation and loaded on an agarose gel following size selection and gel cleanup. TapeStaion was performed to the PCR products to ensure library quality. Finally, the library was cloned into the reporter plasmid (see below), directly downstream to CMV promoter and upstream to HaloTag start codon. Specifically, 800ng of the second PCR product with 160ng of the reporter plasmid were added to a 200ul PCR reaction divided into 8 25ul reactions, using Kapa HiFi HotStart polymerase (Roche, #07958927001). PCR included 25 cycles at Tm of 68°C. Then, the pooled PCR product was treated with 10ul DpnI for 1h at 37°C to digest the methylated parental plasmid, and purified using AMpure beads (Beckman, A63881) at a 0.6:1 beads:sample ratio according to the manufacturer’s protocol. Purified PCR product was transformed into *Escherichia coli* electrocompetent bacteria (Lucigen, 60052-4) and plated on 12 x 15-cm LB/Amp agar plates. To estimate the total number of transformants, a small fraction was serially diluted and plated on separate plates for colony counting. Based on these counts, we ensured that the total number of colonies provided more than 1000-fold library coverage. Colonies were scraped off the plates and DNA was extracted using midi-prep kit (Macherey-Nagel, 740410.50).

### Cloning and plasmid preparation

To generate the reporter plasmid, a pDONR221 plasmid containing the construct of interest was first generated (terminator and polyA signals were added downstream to HaloTag sequence attached to mTurquoise fluorescence protein sequence (a gift from Prof. Noam Ziv), using Gibson Assembly (NEB, E2611), and then transferred to pDONR221) for subsequent Gateway cloning. The cloned constructs were then transferred into the pLenti CMV Blast DEST (706-1) destination vector (Addgene plasmid #17451), which confers Blasticidin resistance using the Gateway LR reaction (Thermo Fisher Scientific, #11791020).

### Lentiviral production, infection, and generation of stable cell lines

U2OS and HEK293T cells were cultured in standard DMEM supplemented with 10% FBS, 1% Penicillin-Streptomycin in 37°C in a 5% CO2 incubator. U2OS cells with integrated miniUTRs were maintained in a medium supplemented with 2.5ug/ml Blasticidin (BioPrep, ABB10).

For virus production, HEK293T cells were seeded on 15 x15cm plates. One day post seeding, cells were exposed to chloroquine diphosphate (Sigma-Aldrich, C6628-25G) in a final concentration of 25µM for 5 hours and then washed and co-transfected with a mix of library-lenti plasmid together with packaging and envelope plasmids (PLP1, PLP2 and VSVG), using PEI transfection reagent (Thermo Fisher Scientific, 24765-2) according to the manufacturer’s instruction. Six hours later media were replaced, and virus particles were collected 48-72 hours post transfection. Collected media was clarified by centrifugation at 500g for 5 minutes then filtered using 0.45 µm filter and stored at −80°C. Viral titer, MOI, was determined by infecting cells with serial dilutions of the viral stock and quantifying the percentage of mTurquoise-positive cells using flow cytometry.

For large-scale infections, U2OS cells were seeded in 15cm plates, and 24 hours post seeding, medium was changed and supplemented with Hexadimethrine bromide (Polybrene, Sigma-Aldrich, H9268-5G) at a final concentration of 8 ug/ml. Cells were then infected with virus at a multiplicity of infection (MOI) of 0.1 to ensure single-virus integration per cell. One day post infection, medium was changed and 72 hours post infection, mTurquoise-positive cells were isolated using BD FACSMelody Cell Sorter. More than 1000-fold library coverage was maintained during sorting. Stable cell lines were generated by selection with 2.5µg/ml Blasticidin.

### Polysome profiling, fractionation and RNA extraction

U2OS cells with integrated miniUTR library were seeded in 15cm plates. A 1000-fold library coverage was maintained throughout the entire procedure. One day post seeding, cells were either exposed to ER stress (DTT 3mM, Sigma-Aldrich, D0632, n=3 biological replicates) or left untreated as control (n=6 biological replicates). Three hours post stress, cells were incubated with PBS containing 100µg/ml Cycloheximide (CHX, Sigma-Aldrich, #01810) for 3 minutes, then placed on ice and collected by scraping in ice cold lysis buffer (25mM HEPES pH 6.9, 1% Triton X-100, 300mM KCl, 15mM MgCl2, protease inhibitors (Mercury, MBS5391341ML), 100μg/ml CHX, 1mM DTT, and RNase inhibitor (NEB, M0314)). Cellular membranes were disrupted by passing through a 25G syringe needle 10 times. Then, the lysates were centrifuged for 10min at 15,000 RPM at 4°C, and the supernatant was transferred to new tubes. Absorbance at 260nm was measured using NanoDrop 2000C spectrophotometer. 10% of the sample was stored at −80C for total TRNSeq library preparation. Samples containing equal volume and equal number of 260nm OD units were loaded onto sucrose gradients (see below) and centrifuged for 2 hours at 35,000 RPM at 4°C, using an ultracentrifuge (Beckman Optima XE-90) with Beckman SW-41 Ti swinging-bucket rotor. Importantly, polysome profiling was performed in high-salt conditions, to destabilize vacant monosome assembly and allow quantification of mRNA-engaged monosomes. UV polysome profiles were obtained using the TriaxTM flowcell (BioComp Instruments). Polysomal fractions were collected using a Gilson FC203B fraction collector, with 24 equal volume (450μl) fractions per sample. Following polysome fractionation, the fractions were combined into three pools, Monosomes, Midsomes (2-4 ribosomes) and Polysomes (5 ribosomes or more). RNA was extracted using TRI Reagent (Sigma-Aldrich, T9424), by adding x3 of pool volume, following the manufacturer’s protocol.

The high-salt sucrose solutions were prepared according to the following recipe: 25mM HEPES pH 6.9, 300mM KCl, 15mM MgCl2, with 10% or 50% sucrose. 10% - 50% sucrose gradients were prepared by mixing the two solutions, using BioComp gradient master, according to the manufacturer’s instruction. Protease inhibitors (Mercury, MBS5391341ML), 100μg/ml CHX, 1mM DTT, and RNase inhibitors (NEB, M0314) were added immediately before use.

### TRNSeq library preparation

cDNA was synthesized from polysome-extracted RNA using OneScript Hot Reverse Transcriptase (ABM, G593) using a 5’-phosphorylated primer specific to HaloTag sequence (see Table S1). The primer included an adapter sequence and U for subsequent steps in the library preparation.

Synthesis was done in four parallel reactions per sample to ensure diversity. Reactions were incubated for 30min at 65°C, then 15min at 70°C, 10min at 75°C and 5min at 95°C for reaction termination. Next, RNAse treatment was performed (RNAseA (Sigma-Aldrich, R4642), RNAseH (NEB, M2097)). Reactions were re-pooled and went through AmpureXP beads cleanup (Beckman, A63881) at a 1.8:1 beads:sample ratio according to the manufacturer’s protocol. Next, single stranded cDNA were circularized using CircLigase (Epicentre, CL4115K) followed by USER treatment (NEB, M5505). To add the NGS sequencing primers, adapters and indexes, we performed two-step PCR using Phusion polymerase (NEB, M0535). First, NGS sequencing primers were added (see Table S1) for each sample, 4 parallel reactions were conducted to reduce amplification bias and ensure representative coverage. Notably, the reverse primer was designed to anneal to a sequence upstream of the cDNA synthesis primer, thereby preventing nonspecific or false priming events. The first PCR was followed by re-pooling the reactions and AmpureXP beads cleanup (Beckman, A63881) at a 1.1:1 beads:sample ratio according to the manufacturer’s protocol. In the second PCR, NGS adapter and indexes were added (see Table S1) followed by precipitation and loading on an 8% TBE gel. Finally, size selection was performed, and library quality was assessed using TapeStation (Agilent Technologies, #5067-5584). For library construction cartoon see Fig. S9.

### TRNSeq analysis – initial read mapping, quasi-absolute quantification using qPCR, and TR score calculation

Fastq files were mapped to miniUTR-reference library index using STAR aligner^57^. miniUTRs with low representation across all fractions were excluded from further analysis (non-normalized RPM < 0.0312). To normalize to total RNA levels in each fraction, in order to obtain a quasi-absolute translation quantification, cDNA was synthesized from RNA using LunaScript (NEB, M3010L), then qPCR was performed using Luna universal qPCR Master mix (NEB, M3003E), to quantify the amounts of HaloTag (see Table S1). A normalization factor was calculated using the HaloTag RNA levels measured by qPCR, normalized to the total RNA extracted from each fraction and further adjusted to a reference sample in each experiment, to minimize inter-day variability (qPCR_norm). Finally, normalized RPM was calculated for each miniUTR as follows:

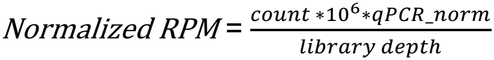

While the polysome-to-monosome ratio indicated a 22.7-fold reduction, this estimate is affected by the simultaneous increase in monosomes and decrease in polysomes. When quantifying the reporter RNA across monosome and polysome fractions by qPCR (see Methods), we found a 6.4-fold reduction, which we used as a more representative estimate of translational repression under ER stress.

The Translation Score (TR score) represents the average of the normalized RPM of each miniUTR, where each fraction RPM was weighted by the average number of ribosomes in the fraction, as in Dvir et al.^22^. Subsequently, replicate TR scores were averages and the TR score was normalized to the median of both conditions combined.

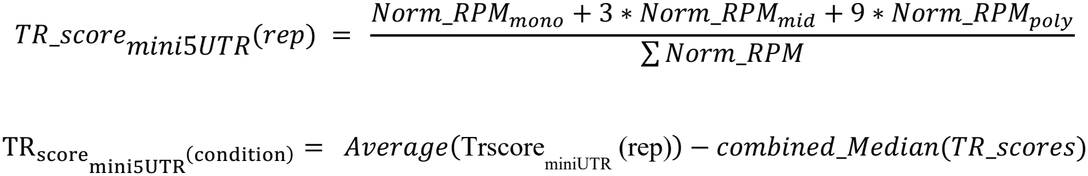

### Hierarchical clustering of miniUTRs

Hierarchical clustering was performed separately for control and ER stress conditions using Euclidean distance and weighted average linkage. Prior to clustering, log2 RT-qPCR-normalized RPM values were Z-score standardized for each miniUTR across samples within each condition. The same set of miniUTRs was used for clustering under both conditions. miniUTRs falling between the defined clusters were excluded from downstream cluster analyses, resulting in a total of 10,871 and 10,513 miniUTRs retained under control and ER stress conditions, respectively.

### Ribosome footprint profiling and RNA-seq datasets

Transcriptomics, using polyA selected RNA sequencing, and translatome mapping, using Ribosome footprint profiling, were conducted in triplicate for U2OS ER stress experiments, in a single replicate for NIH-3T3 ER stress ribosome footprint profiling and in duplicate for all other conditions. U2OS human cells were exposed to ER stress (DTT 3mM, Sigma-Aldrich, D0632) for 3h, NIH-3T3 cells were exposed to proteasome inhibitor (1uM MG132, Sigma-Aldrich, M7449) for 2 and 7 hours, and to DNA damage (1uM Doxorubicin, Sigma-Aldrich, D1515) for 2 and 7 hours. Control samples were maintained under identical conditions without stress treatment. For RNA-seq, RNA was extracted using the RNeasy Mini kit (Qiagen, #74104) with on-column DNAse (Qiagen, #79254) treatment. Libraries were prepared using the NEBnext Ultra II Directional RNA library prep kit (NEB, E7760) with polyA selection and sequenced using Illumina Nextseq 500/2000 or the BGI DNBseq platform, with read length of 100 bases. Illumina Nextseq 500 was used for QC and validation of the results from the BGI platform. Libraries were sequenced to a depth of 10-80M reads per library. Ribosome footprint profiling was performed in house as in Sabath et al.^36^ and libraries were sequenced using an Illumina Nextseq 500 or 2000 platform.

For other stresses analyzed in this study, we processed previously published data. Sodium arsenite data were obtained from^35^, all other datasets were generated in our lab and previously published, including: senescence data^36^, NIH-3T3 oxidative (H2O2) and osmotic (KCl) stress^34^. NIH-3T3 Heat shock^33^. For PERK data and ER stress in NIH-3T3 and MEF cells, Ribosome footprint profiling was previously published^25^ and RNA-seq was generated as described above.

### RNA-seq and Ribo-seq analysis – read mapping and transcript quantification

For RNA-seq analysis, preliminary filtering of sequences was performed. The raw reads were mapped to sequences of rRNAs and tRNAs using the STAR aligner^57^, with all mapped reads discarded. Following filtering, the remaining raw reads were mapped to either hg19 human genome or mm10 mouse genome, using the STAR aligner with the following parameters: --outFilterMatchNminOverLread 0.6.

For Ribo-seq, mapping and quantification was performed as in Sabath et al.^36^. Briefly, raw reads post adapter or polyA trimming were mapped to sequences of rRNAs and tRNAs using the STAR aligner, with all mapped reads discarded. Following filtering, the remaining reads were mapped to hg19 or mm10 version of the genome using RefSeq-modified coding sequences (CDSs), which were clipped by 30 nucleotides from the start and end of each CDS, to eliminate effects of positional bias in these areas. The mapping was done using the Bowtie2 aligner^58^. After alignment of RNA-seq and Ribo-seq samples, quantification was performed using the RSEM software package^55^, to obtain both raw read counts and TPM (Transcripts Per Million) values for every gene and every isoform in the annotation.

### Generation of single miniUTR reporter constructs and stable reporter cell lines

To generate the single reporter plasmids, four miniUTR clones were selected from the TRNseq library: two lowly structured miniUTRs and two highly structured miniUTRs. The highly structured miniUTRs were selected from miniUTR showing strong repression under ER stress (miniUTRs within the bottom 1% of ΔTR score (TRscore (ER stress) – TRscore(Control)), with higher TR scores in control compared with ER stress). These clones were also selected from the top 15% of secondary structure levels. In contrast, the lowly structured miniUTRs were selected from clones within the top 10% of ΔTR score, and from the bottom 5% of secondary structure levels.

Two of the single miniUTR clones (highly structured clone 2 and lowly structured clone 2), were cloned using Gibson Assembly kit (NEB, E2611). Both the reporter plasmid and the miniUTR inserts were amplified by PCR using primers in Table S1. The amplified vector and insert fragments were then assembled using Gibson Assembly according to the manufacturer’s instructions. The other two single miniUTR clones, highly structured clone 1 and lowly structured clone 1, were cloned using the RF cloning method. For highly structured clone 1, the miniUTR sequence was amplified directly from the miniUTR library pool using primers in Table S1. For the lowly structured clone 1, which contained two uATGs, the uATG sequences were mutated, in order to separate the effect of RNA structure from potential uATG-mediated regulation, by switching the T and G bases, thus maintaining the same GC content, while minimizing changes in predicted secondary structure (MFE of −12 and −13.6 kcal/mol, before and after mutation, respectively, both within the bottom 0.5% of predicted secondary structure levels in the miniUTR library). This mutated miniUTR sequence was ordered as overlapping oligonucleotide fragments, listed in Table S1, and assembled by PCR to generate the uAUG-free miniUTR insert. The other three clones did not have uATGs. For both RF-cloned constructs, the miniUTR inserts were further amplified with primers containing plasmid-flanking regions, using primers from the second step of the library construction (see above). These PCR products were then used to insert the miniUTR sequences into the reporter plasmid using Phusion Polymerase (NEB, M0535). All final plasmids were verified by sequencing.

Lenti viruses were then produced for each single miniUTR reporter construct as described above for the TRNseq library. U2OS cells were infected at low MOI, following the same procedure used for library virus production and stable cell line generation above. Reporter-positive cells were isolated by sorting based on mTurquoise fluorescence levels using the BD FACSMelody sorter. Following sorting, cells were expanded under Blasticidin selection to maintain stable expression of the reporter plasmid.

### Measurement of newly synthesized protein under miniUTR using HaloTag labeling and flow cytometry

Single miniUTR stable U2OS reporter cell lines were seeded in 24-well plates. 24 hours after seeding, pre-existing HaloTag proteins were blocked by incubating the cells with 65µM non-fluorescent HaloTag ligand, 7-bromo-1-heptanol^59^ (7-BRO, Sigma-Aldrich, #310913), for 2 hours. Cells were then washed 4 times with fresh medium and incubated for 3 hours with 100nM Janelia Fluor 570 HaloTag ligand^59,60^ (JF570), in the presence or absence of ER stress (200nM Thapsigargin, Sigma-Aldrich, T9033). For experiments with pathway inhibitors, cells were treated with pathway inhibitors together with the HaloTag ligand and stress: mTOR inhibitor (1uM Torin2, Sigma-Aldrich, SML1224), eIF4A inhibitor^39^ (25nM Rohitinib/RHT, gift from Prof. John Porco), PERK inhibitor (1µM GSK2656157, Mercury, MBS5046510001), or integrated stress response inhibitor (150nM ISRIB, Sigma-Aldrich, SML0843). Each experiment was performed with same-day three biological replicates per condition, all used in the plots in Fig. 6, S7. After 3 hours of treatment, cells were incubated in PBS containing 100µg/ml cycloheximide (CHX, Sigma-Aldrich, #01810) for 3 min, then trypsinized in the presence of 100µg/m CHX, resuspended in medium containing 100µg/m CHX, and kept on ice until flow cytometry analysis.

Fluorescence measurements were performed using an LSRFortessa flow cytometer. mTurquoise fluorescence, representing steady-state expression under each miniUTR, was measured using the 405nm laser and a 525/50 filter. JF570-HaloTag fluorescence, representing newly synthesized reporter protein, was measured using the 561nm laser and a 610/20 filter. Flow-cytometry data were analyzed by first gating on single cells, followed by selection of mTurquoise-positive and HaloTag-positive cells. For each sample, the median HaloTag fluorescence was divided by the median mTurquoise fluorescence to represent the newly synthesized protein. Biological replicates were then averaged for each condition (Fig. 6, S7). Statistical significance between conditions was assessed using t-test. These experiments were repeated several times with independent biological replicates (different days).

### Matching analyses to control for 5′UTR length and uAUG-related confounders

To reduce potential confounding effects in the analysis of endogenous transcript translation, random sampling with matching approaches were applied before comparing ribosome occupancy between groups. Matching was performed by randomly downsampling transcripts to obtain comparable distributions of the potential confounding variable, either 5′UTR length or uAUG counts. For 5′UTR length matching, transcripts were divided into fixed 20-nt length bins. Within each bin, the minimum number of transcripts available across the three RNA-structure groups was determined, and an equal number of transcripts was randomly sampled without replacement from each group. For uAUG-count matching, the same procedure was applied to each exact uAUG count. This approach ensured identical sample sizes across the three RNA-structure groups and identical distributions of either binned 5′UTR lengths or uAUG counts, while maximizing the number of retained transcripts for comparison. Matching quality was assessed using cumulative distribution plots and two-sample Kolmogorov–Smirnov tests (Fig. S5K-L). Ribosome occupancy was visualized using violin plots, and statistical comparisons were performed using Wilcoxon rank-sum tests. To assess the robustness of the observed trends, each matching procedure was repeated 1,000 times, and the median ribosome occupancy was calculated for each group in each iteration. The resulting distributions of medians were used to assess the consistency of the observed differences across randomly matched subsets (Fig. S5K-L).

### Analysis of synergistic/antagonistic translational regulation by ordered two-uORF architectures

To determine whether ordered two-uORF architectures effects on translation deviated from an expected (additive) model based on the effects of each uORF alone, a random resampling analysis was performed for all nine ordered two-uORF combinations of the three uORF types: upstream, overlapping out-of-frame, and overlapping in-frame. Prior to the analysis, TR scores were centered by subtracting the mean TR score of the entire miniUTR population for each condition separately. For each two-uORF architecture, two groups of miniUTRs containing a single uORF corresponding to the first and second uORF types were independently sampled, with each sample size equal to the number of miniUTRs containing the corresponding two-uORF architecture. miniUTRs from the two sampled groups were randomly paired in a one-to-one manner, and their respective TR scores were summed. The average of the summed TR scores was then calculated to estimate the expected mean TR score under an additive model. This procedure was repeated 10,000 times to generate an expected distribution for each architecture. A background distribution was generated using the same procedure but sampling from the entire miniUTR population. Empirical p-values were calculated as the smaller of the proportions of expected mean values falling below or at or above the observed mean TR score of the corresponding two-uORF architecture. Z-scores were calculated by the mean of the distributions after subtracting expected from observed values, and dividing by the standard deviation of the expected distribution, generated by random sampling. The analysis was performed separately for control conditions and ER stress.

## Acknowledgements

This project received funding from the European Research Council under the European Union’s Horizon 2020 programme Grant 677776. We thank the Israel Science Foundation 694/18, Rappaport Family Institute for Research in the Medical Sciences and the NYU-TICC grant initiative for their funding support. We acknowledge the support of the Azrieli Foundation for funding this research.

## Author Contributions Statement

Conceptualization and Supervision: RS. Methodology, Investigation, Formal analysis, Data analysis: NS, with help from TK and FLA. Writing: RS and NS.

---

**Table S1.**
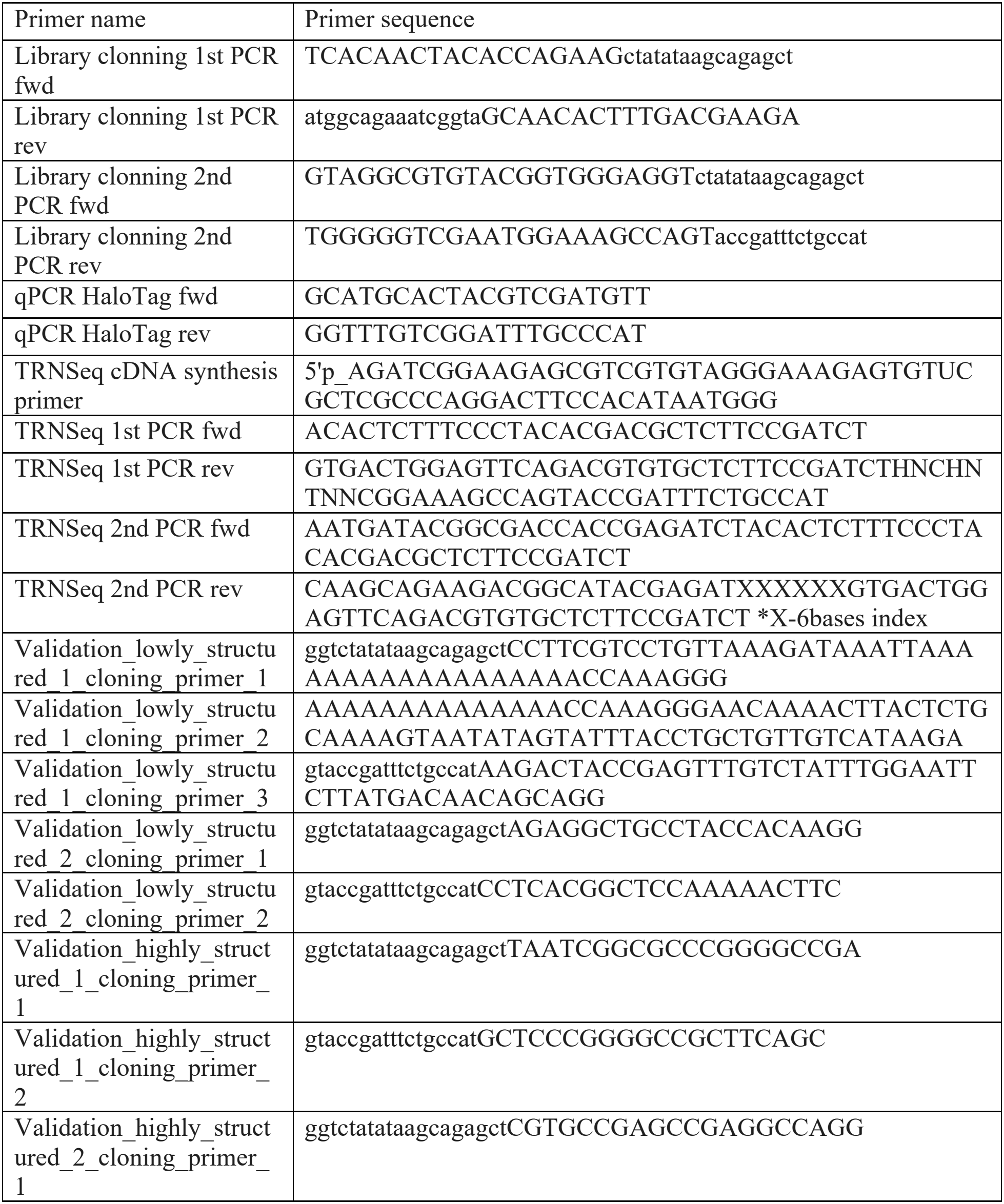
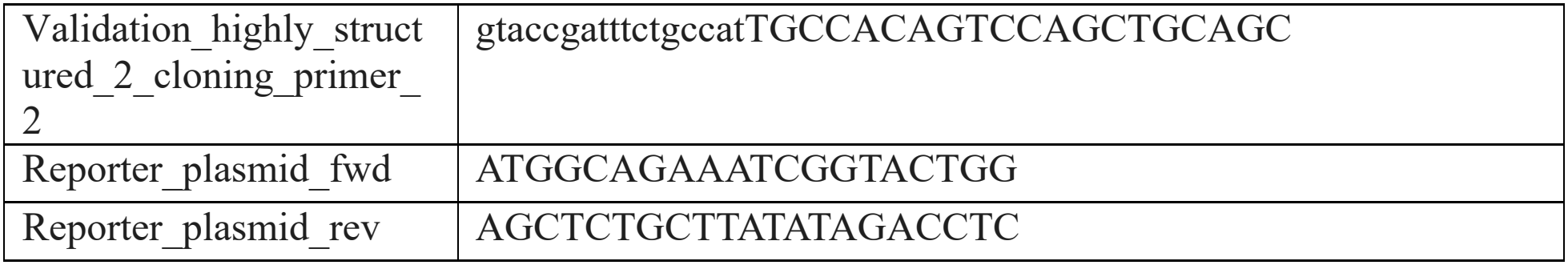
Primers used in this study.

## References

1. A S. K., Martin, B. & E, W. A. Translational regulation of gene expression during conditions of cell stress. Mol. Cell 40, 228–237 (2010).

2. Kaul, G., Pattan, G. & Rafeequi, T. Eukaryotic elongation factor-2 (eEF2): its regulation and peptide chain elongation. Cell Biochem. Funct. 29, 227–234 (2011).

3. Hetz, C. & Papa, F. R. The Unfolded Protein Response and Cell Fate Control. Mol. Cell (2018) doi:10.1016/j.molcel.2017.06.017.

4. Williams, T. D. & Rousseau, A. Translation regulation in response to stress. FEBS J. 291, 5102–5122 (2024).

5. G, H. A., P, I. I. & Nahum, S. Translational control by 5’-untranslated regions of eukaryotic mRNAs. Science 352, 1413–1416 (2016).

6. Mykhaylo, K. Point mutations define a sequence flanking the AUG initiator codon that modulates translation by eukaryotic ribosomes. Cell 44, 283–292 (1986).

7. Calvo, S. E., Pagliarini, D. J. & Mootha, V. K. Upstream open reading frames cause widespread reduction of protein expression and are polymorphic among humans. Proc. Natl. Acad. Sci. U. S. A. 106, 7507 (2009).

8. Christopher U.T. Hellen & Peter Sarnow. Internal ribosome entry sites in eukaryotic mRNA molecules. Genes Dev. 15, 1593–1612 (2001).

9. Nostrand, E. L. V. et al. Principles of RNA processing from analysis of enhanced CLIP maps for 150 RNA binding proteins. Genome Biol. (2020) doi:10.1186/s13059-020-01982-9.

10. Araujo, P. R. et al. Before It Gets Started: Regulating Translation at the 5’ UTR. Comp. Funct. Genomics 2012, 475731 (2012).

11. HA, M. & AA, T. Control of eukaryotic protein synthesis by upstream open reading frames in the 5’-untranslated region of an mRNA. Biochem. J. 367, 1–11 (2002).

12. Renz, P. F., Valdivia-Francia, F. & Sendoel, A. Some like it translated: small ORFs in the 5’UTR. Exp. Cell Res. 396, 112229 (2020).

13. Costa-Mattioli, M. & Walter, P. The integrated stress response: From mechanism to disease. Science 368, eaat5314 (2020).

14. Pei-Dong, L., Heather P., H. & David, R. Translation reinitiation at alternative open reading frames regulates gene expression in an integrated stress response. J. Cell Biol. 167, 27–33 (2004).

15. Krishna M., V. & Ronald C., W. Reinitiation involving upstream ORFs regulates ATF4 mRNA translation in mammalian cells. Proc. Natl. Acad. Sci. U. S. A. 101, 11269–11274 (2004).

16. Palam, L. R., Baird, T. D. & Wek, R. C. Phosphorylation of eIF2 facilitates ribosomal bypass of an inhibitory upstream ORF to enhance CHOP translation. J. Biol. Chem. 286, 10939–10949 (2011).

17. Watatani, Y. et al. Stress-induced translation of ATF5 mRNA is regulated by the 5’-untranslated region. J. Biol. Chem. 283, 2543–2553 (2008).

18. Zhang, J. & Shi, Y. An Upstream Open Reading Frame (5’-uORF) Links Oxidative Stress to Translational Control of ALCAT1 through Phosphorylation of eIF2α. Free Radic. Biol. Med. 214, 129–136 (2024).

19. Ingolia, N. T., Lareau, L. F., & Jonathan S. Weissman. Ribosome profiling of mouse embryonic stem cells reveals the complexity and dynamics of mammalian proteomes. Cell (2011) doi:10.1016/j.cell.2011.10.002.

20. Lee, S. et al. Global mapping of translation initiation sites in mammalian cells at single-nucleotide resolution. Proc. Natl. Acad. Sci. U. S. A. 109, E2424–2432 (2012).

21. Claudia, F. et al. Genome-wide search for novel human uORFs and N-terminal protein extensions using ribosomal footprinting. Genome Res. 22, 2208–2218 (2012).

22. Dvir, S. et al. Deciphering the rules by which 5’-UTR sequences affect protein expression in yeast. Proc. Natl. Acad. Sci. U. S. A. (2013) doi:10.1073/pnas.1222534110.

23. Sample, P. J. et al. Human 5′ UTR design and variant effect prediction from a massively parallel translation assay. Nat. Biotechnol. (2019) doi:10.1038/s41587-019-0164-5.

24. Reimão-Pinto, M. M., Castillo-Hair, S. M., Seelig, G. & Schier, A. F. The regulatory landscape of 5’ UTRs in translational control during zebrafish embryogenesis. Dev. Cell 60, 1498–1515.e8 (2025).

25. Gonen, N., Sabath, N., Burge, C. B. & Shalgi, R. Widespread PERK-dependent repression of ER targets in response to ER stress. Sci. Rep. (2019) doi:10.1038/s41598-019-38705-5.

26. Thomas G., J., Antonio A., B. & Alexander F., G. Upstream ORFs are prevalent translational repressors in vertebrates. EMBO J. 35, 706–723 (2016).

27. Calkhoven, C. R., Muller, C. & Leutz, A. Translational control of C/EBPα and C/EBPβ isoform expression. Genes Dev. 14, 1920 (2000).

28. May, G. E. et al. Unraveling the influences of sequence and position on yeast uORF activity using massively parallel reporter systems and machine learning. eLife 12, e69611 (2023).

29. Barbosa, C., Peixeiro, I. & Romão, L. Gene Expression Regulation by Upstream Open Reading Frames and Human Disease. PLoS Genet. (2013) doi:10.1371/journal.pgen.1003529.

30. Kozak, M. S. A short leader sequence impairs the fidelity of initiation by eukaryotic ribosomes. Gene Expr. 1, 111 (1991).

31. Elfakess, R. et al. Unique translation initiation of mRNAs-containing TISU element. Nucleic Acids Res. 39, 7598–7609 (2011).

32. Lorenz, R. et al. ViennaRNA Package 2.0. Algorithms Mol. Biol. (2011) doi:10.1186/1748-7188-6-26.

33. Shalgi, R. et al. Widespread regulation of translation by elongation pausing in heat shock. Mol. Cell 49, 439–452 (2013).

34. Hadar, S., Meller, A., Saida, N. & Shalgi, R. Stress-induced transcriptional readthrough into neighboring genes is linked to intron retention. iScience 25, 105543 (2022).

35. Oh, S. et al. Medulloblastoma-associated DDX3 variant selectively alters the translational response to stress. Oncotarget 7, 28169–28182 (2016).

36. Sabath, N. et al. Cellular proteostasis decline in human senescence. Proc. Natl. Acad. Sci. U. S. A. (2020) doi:10.1073/pnas.2018138117.

37. Farenhem, K., Whitfield, T. W., Chouloute, A. & Jain, A. Transcriptome-wide RNA accessibility mapping reveals structured RNA elements and pervasive conformational rearrangements under stress. Preprint at 10.1101/2025.06.05.658101 (2025).

38. Gonen, N., Meller, A., Sabath, N. & Shalgi, R. Amino Acid Biosynthesis Regulation during Endoplasmic Reticulum Stress Is Coupled to Protein Expression Demands. iScience (2019) doi:10.1016/j.isci.2019.07.022.

39. Chu, J. et al. Amidino-Rocaglates: A Potent Class of eIF4A Inhibitors. Cell Chem. Biol. 26, 1586–1593.e3 (2019).

40. Nicholas T, I., Sina, G., John R. S., N. & Jonathan S., W. Genome-wide analysis in vivo of translation with nucleotide resolution using ribosome profiling. Science 324, 218–223 (2009).

41. Chew, G.-L., Pauli, A. & Schier, A. F. Conservation of uORF repressiveness and sequence features in mouse, human and zebrafish. Nat. Commun. 7, 11663 (2016).

42. Pisarev, A. V., Kolupaeva, V. G., Yusupov, M. M., Hellen, C. U. T. & Pestova, T. V. Ribosomal position and contacts of mRNA in eukaryotic translation initiation complexes. EMBO J. 27, 1609–1621 (2008).

43. Harding, H. P., Zhang, Y. & Ron, D. Protein translation and folding are coupled by an endoplasmic-reticulum-resident kinase. Nature 397, 271–274 (1999).

44. Harding, H. P. et al. Regulated translation initiation controls stress-induced gene expression in mammalian cells. Mol. Cell 6, 1099–1108 (2000).

45. Lee, Y.-Y., Cevallos, R. C. & Jan, E. An upstream open reading frame regulates translation of GADD34 during cellular stresses that induce eIF2alpha phosphorylation. J. Biol. Chem. 284, 6661–6673 (2009).

46. Delli Ponti, R., Marti, S., Armaos, A. & Tartaglia, G. G. A high-throughput approach to profile RNA structure. Nucleic Acids Res. 45, e35 (2017).

47. Mizrahi, O. et al. Virus-Induced Changes in mRNA Secondary Structure Uncover cis-Regulatory Elements that Directly Control Gene Expression. Mol. Cell 72, 862–874.e5 (2018).

48. Hess, M. A. & Duncan, R. F. Sequence and structure determinants of Drosophila Hsp70 mRNA translation: 5’UTR secondary structure specifically inhibits heat shock protein mRNA translation. Nucleic Acids Res. 24, 2441–2449 (1996).

49. Iserman, C. et al. Condensation of Ded1p Promotes a Translational Switch from Housekeeping to Stress Protein Production. Cell 181, 818–831.e19 (2020).

50. Dmitriev, S. E., Terenin, I. M., Rubtsova, M. P. & Shatskiĭ, I. N. Minor secondary-structure variation in the 5’-untranslated region of the beta-globin mRNA changes the concentration requirements for eIF2. Mol. Biol. (Mosk.) 37, 494–503 (2003).

51. Payea, M. J. et al. Senescence suppresses the integrated stress response and activates a stress-remodeled secretory phenotype. Mol. Cell 84, 4454–4469.e7 (2024).

52. Novoa, I., Zeng, H., Harding, H. P. & Ron, D. Feedback inhibition of the unfolded protein response by GADD34-mediated dephosphorylation of eIF2alpha. J. Cell Biol. 153, 1011–1022 (2001).

53. Woo, Y. M. et al. TED-Seq Identifies the Dynamics of Poly(A) Length during ER Stress. Cell Rep. 24, 3630–3641.e7 (2018).

54. Sidrauski, C., McGeachy, A. M., Ingolia, N. T. & Walter, P. The small molecule ISRIB reverses the effects of eIF2α phosphorylation on translation and stress granule assembly. eLife 4, (2015).

55. Li, B. & Dewey, C. N. RSEM: Accurate transcript quantification from RNA-Seq data with or without a reference genome. BMC Bioinformatics 12, 1–16 (2011).

56. Karolchik, D. et al. The UCSC Table Browser data retrieval tool. Nucleic Acids Res. 32, (2004).

57. Dobin, A. et al. STAR: ultrafast universal RNA-seq aligner. Bioinformatics 29, 15–21 (2013).

58. Langmead, B. & Salzberg, S. L. Fast gapped-read alignment with Bowtie 2. Nat. Methods 9, 357–359 (2012).

59. Merrill, R. A. et al. A robust and economical pulse-chase protocol to measure the turnover of HaloTag fusion proteins. J. Biol. Chem. 294, 16164–16171 (2019).

60. Binns, T. C. et al. Rational Design of Bioavailable Photosensitizers for Manipulation and Imaging of Biological Systems. Cell Chem. Biol. 27, 1063–1072.e7 (2020).

